# A low-cost 3D-printed nanoparticle nebuliser for distributing nanodiamonds

**DOI:** 10.64898/2026.12.18.774838

**Authors:** Holly Caplan, Brian R. Patton

## Abstract

Many characterisation techniques for nanoparticles require a homogenous, uniform deposition of particles onto a suitable substrate. Simple deposition techniques, such as the ‘drop-cast’ method, easily create large clusters of particles such as seen with the ‘coffee-ring’ effect. The use of devices such as spin-coaters gives better coverage, typically requiring ml quantities of nanoparticle solution to create an even and random distribution pattern. Furthermore, these commercial devices can be expensive and can generate a significant amount of waste. This paper presents three variants of a nebuliser design that uses a low-cost piezoelectric transducer disc as its core depositing element. We have demonstrated the nebuliser designs’ ability to produce a uniform and random distribution of nanoparticles with as little as 200 *µ*L of nanoparticle containing solution. We found it to be a reliable and repeatable depositing technique. The design variations we present support different levels of cost, user-friendliness and experimental control that can be tailored to the needs of the end user.

## Introduction

A key technical concern in the study of the properties of nanoparticles is ensuring a uniform distribution of nanoparticles on a substrate(1). The causes for non-optimal distribution will vary from material to material, but there are some commonalities: a high surface energy for individual nanoparticles can cause them to agglomerate together when drying from a solution onto a substrate(2). This paper was inspired by our research into nanodiamonds (ND) containing nitrogen-vacancy (NV) centers, which are defects in the diamond lattice whose optical properties are sensitive to their local environment (3). Changes in the environment such as temperature or magnetic field can be read out optically by exciting the nanodiamonds with a laser and measuring changes in their emitted light. When characterising ND for such sensing applications it is typical to deposit them from solution onto a glass substrate, such as a microscope coverslip. This leads directly to the problems mentioned above: Clustered ND will lead to inhomogenous broadening in the optical response due to potential differences in size, internal strain and surface chemistry from particle to particle, even in relatively homogenous preparations. These ensemble effects typically degrade performance below what could be obtained from individual particles. Obtaining uniform distributions of monodisperse particles is therefore crucial to our research. More generally, any nanoparticle’s physical, optical, and electronic behaviour can depend fundamentally on its spatial organisation, the distances between particles, and how they assemble collectively (2, 4).

The easiest method of depositing nanoparticles is called ‘drop-casting’, which involves pipetting a small volume of nanoparticle solution onto a substrate and letting it dry, with- or without additional mechanical agitation to spread the solution across the substrate. With this technique, a ‘coffee ring’ style distribution (5, 6) can often be seen. As the droplet dries, the particles near the liquid-to-air interface sweep into a concentrated linear distribution, as seen in Figure 1.(a) and highlighted by a dashed box. As a result, surfaces prepared with this method are typically dominated by alternating regions of almost continuous agglomeration (either due to the coffee-ring effect or other agglomeration that occurs as the concentration of the solution increases during the evaporative process) alongside regions with no nanoparticles present. While it is possible to find areas with a better distribution of particles, drop casting can be considered to be overall inefficient and wasteful of material for many applications. Figure 1 shows a representative distribution of NDs using the drop-cast deposition method with the images chosen to show a coffee-ring artifact (Fig 1.a) and more general agglomeration (Fig 1.b).

**Fig. 1.**
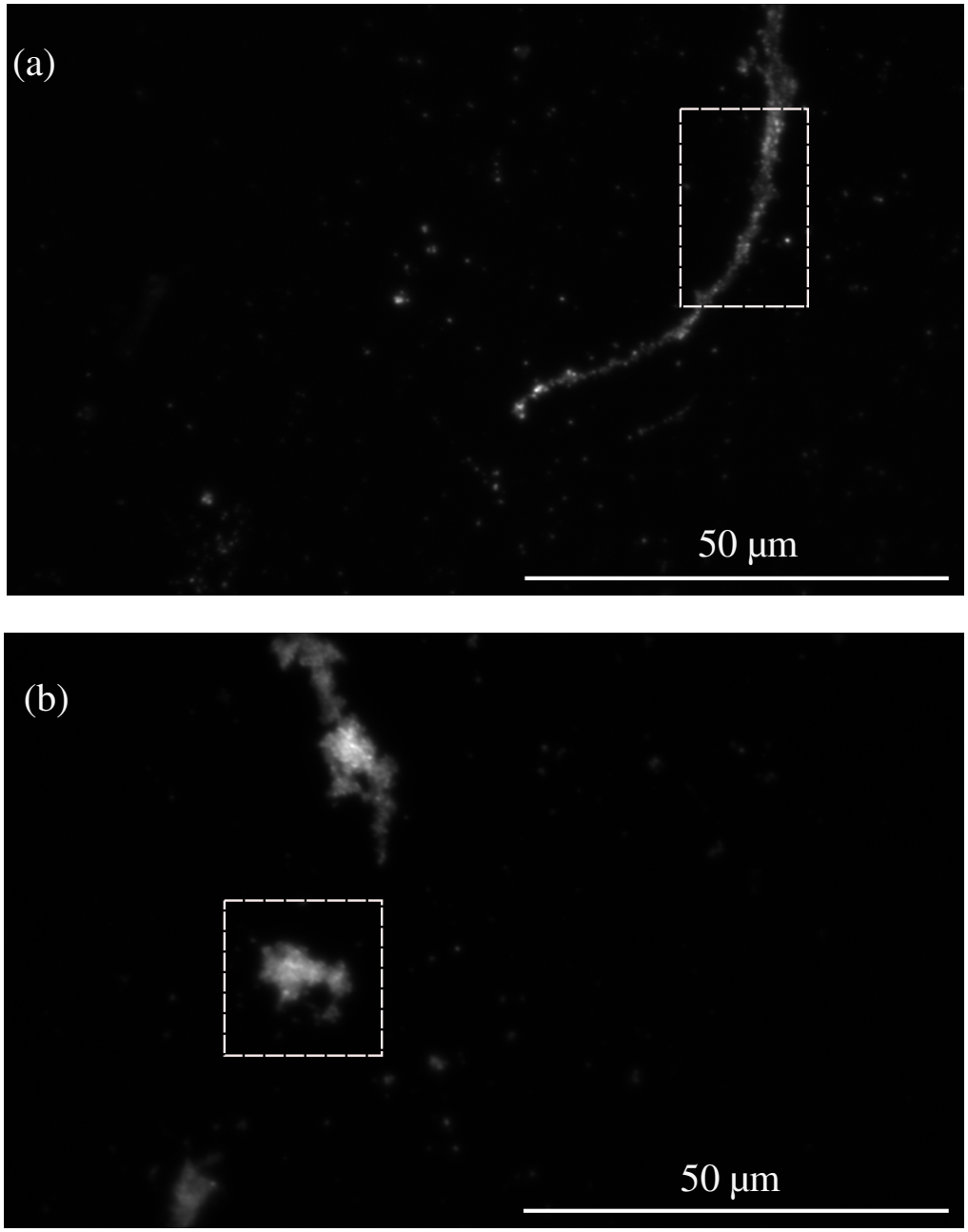
Representative images of 140 nm ND distribution using the drop-cast depositing technique, where (a) and (b) illustrate the ‘coffee-ring’ effect and a typical agglomeration effect, respectively. Both effects are highlighted in a line-dashed box. Note that both images demonstrate areas of dense ND distribution and areas that show no NDs

Spin-coating is another common method for depositing nanoparticles. In this method, the substrate is mechanically- or vacuum-clamped to a chuck that can spin at high rotational speed (100’s to 1000’s RPM) and the nanoparticle solution is dropped onto the substrate. The effect of the spinning substrate is to throw excess material from the substrate, leaving a very thin layer. The combination of the motion and the thin liquid layer leads to a drying effect that minimises the formation of agglomerates. However, spin coating requires relatively expensive equipment and most protocols generate a high amount of waste, with only 2-5% of the dispensed material reaching the substrate intended for coating(7, 8). The remaining 95-98% of the solution is flung onto the coating bowl, that contains the substrate and rotating chuck, and this excess solution is then later discarded.

Hence, in order to provide quantitative measurements and increase reproducibility between experiments, improving the deposition strategy is greatly advantageous.

This paper aims to introduce a low-cost design that is capable of distributing nanoparticles in a controlled and stable manner and that overcomes traditional methods’ limitations. March et al. (9) used a consumer-grade medical nebuliser to deposit NDs for their application in the quantum sensing of magnetic fields. While the results showed a suitable distribution of nanoparticles, a significant drawback of using medical nebulisers is that they require a minimum of 3-5 ml of solution for one use and hence are considered resource-intensive. When we performed initial testing (10) of a similar medical nebuliser for our work we also observed that it gave a good distribution of ND and inspired us to investigate the main mechanism of a medical nebuliser to then adapt it for an efficient nanoparticle distribution method.

Although ‘nebuliser’ is a term commonly used to refer to the medical devices mentioned above, the term can more precisely be considered as a device that performs the atomisation of the liquid. Atomisation, also referred to as aerosolisation, of solutions can be defined as their transformation into a freely-floating distribution of smaller droplets within a gaseous atmosphere (11). The cloud-like appearance of the resulting droplets is due to their small size. The combination of the small number of nanoparticles within each droplet and the rapid drying of a non-contiguous distribution of droplets on the substrate is what prevents the agglomeration described above. As a note: For consistency, we will refer to this process of forming the droplets as atomisation and the resultant suspended droplets as the aerosol. Methods of depositing nanoparticles using atomisation often involve creating a continuous extrusion, through some suitably sized nozzle, of liquid which then subsequently fragments into droplets (11, 12). The resultant aerosol typically comprises a range of droplet sizes. One approach to control for droplet size is to employ an ultrasonic piezoelectric transducer disc (13). These transducers convert electrical energy into high-frequency mechanical vibrations. The metal disc flexing at ultrasonic frequencies draws the nanoparticle solution through a collection of apertures in the disc, often referred to as the mesh (13, 14). It is these apertures which form the nozzles described above. Ultrasonic piezoelectric transducer discs have been applied commercially to many devices such as humidifiers, aroma diffusers and medical nebulisers (15). Current literature has demonstrated that, for a given liquid, droplet formation is strongly influenced by factors including aperture geometry, mesh pore size, and the frequency of the applied ultrasonic excitation (13, 16, 17). With these factors in mind, the devices we describe here have been found to work for dilute solutions within water - applications involving solutions of significantly different liquids (such as high-viscosity solutions) will need testing and might require different aperture geometries than those found in the cheap transducer disks we use. Other factors affecting the geometrical distribution pattern of the droplets include the dispersion angle and atomisation duration (17, 18). We have found that controlling for droplet size and spray duration is sufficient to produce the desired spatial distribution across our microscope coverslips of *≈* 20 *mm* diameter.

## Design and Construction

Given the success in creating a mono-disperse distribution using medical nebulisers, both as described in Rosati et al. (19) and our own initial tests, we decided to design a suitable depositing system based around the piezoelectric transducer discs (PTD) which are the aerosol generator in these devices. Fortunately, there are a wide range of low cost, easily obtainable PTDs that can be bought from multiple online retailers. Since they tend to be resold by smaller businesses on larger retail platforms, it is difficult for us to give specific parts numbers. However, we have found that key search words include “mini-mist maker”, “ultrasonic atomiser humidifier” and “spray humidifier kit”. Figure 2 shows the main parts of one of the typical units that we have had success with. The main attributes of a suitable atomiser kit are: a steel disc plate that has 1100 holes, each with a diameter of 4-5 µm. The PTD resonant frequency is around 108 kHz and the Printed Circuit Board (PCB) driver supplied in multiple atomiser kits we tested (Fig.2) all had 2 modes of use hardwired into the switch. When the switch is pressed once, the atomiser will switch on continuously, and if pressed again, the switch will enter an on/off cycle. In the PCB modules we tested, this mode turned the atomiser on for 10 seconds and then turned it off for 5 seconds. The third press of the switch will shutdown the module. For reference, the atomiser kit used in Figure 2 has Part no.: 500359746A2, manufacturer reference: 500359746A2, however, as highlighted above, this atomiser kit is made or resold through many sources, each with their own manufacturer reference numbers. Therefore, each variant may differ slightly in their product specifications and some quick tests of functionality should be carried out once a suitable kit has been purchased.

**Fig. 2.**
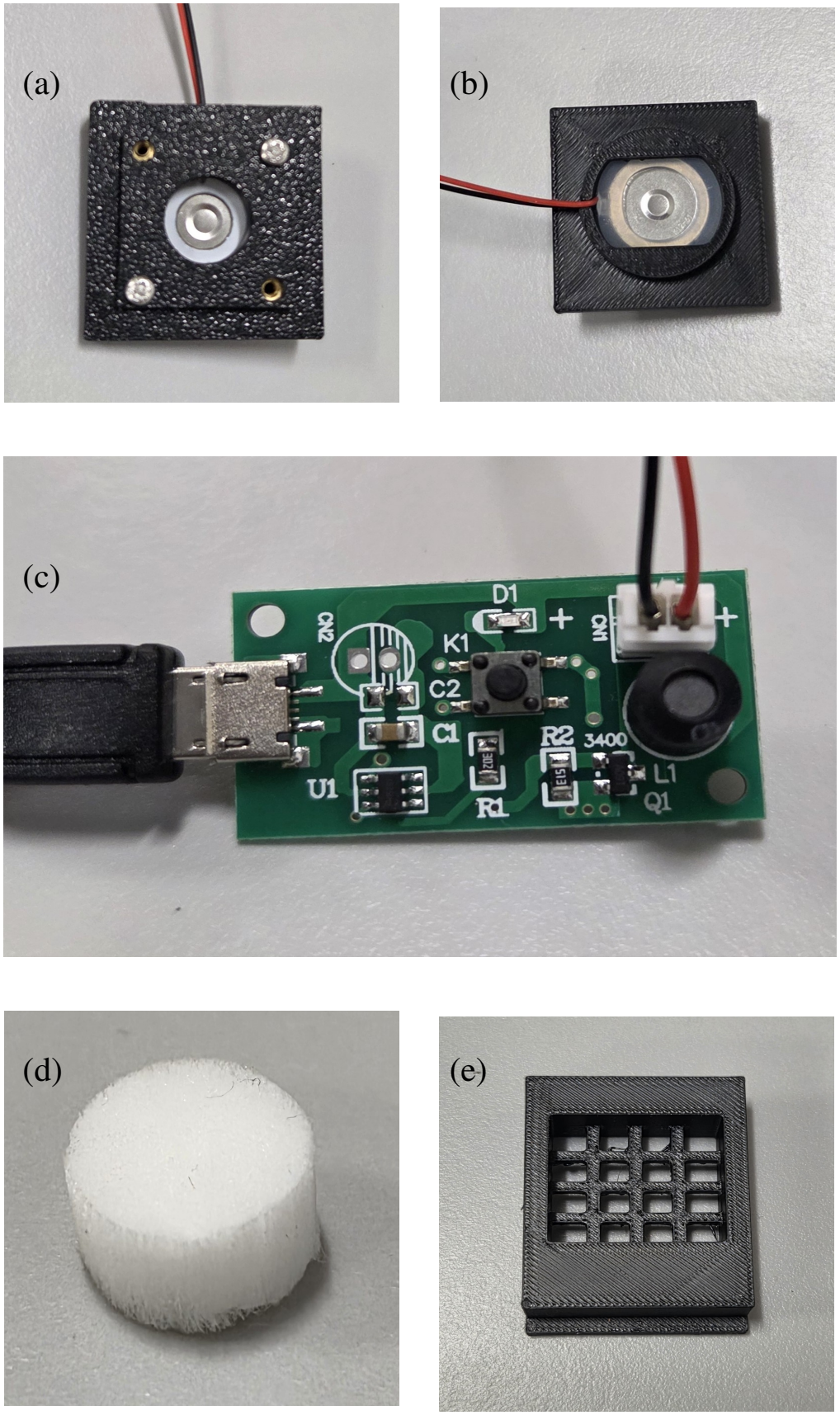
Close-up photos of key components common in all 3 nebuliser designs. (a) & (b) show both sides of the PTD (35×35×2mm) with (a) showing the face where the aerosol is emitted and (b) is the face where the cotton wick with nanoparticle solution is placed. (c) shows the PCB driver of the PTD (35×20×11mm) connected to power with a micro-USB (d) is a close up photo of the resized cotton wick (diameter:10mm) which was cut to 2mm in length. (e) is the sample drawer which holds the substrate that is intended to be coated with nanoparticles (48.5×32×13mm).

A key feature of the kits that we tested is their ability to be switched on or off by shorting a pair of conductive pads on one side of the PCB. This allows us to use a microcontroller to reliably switch the PTD on and off. For our test system, we chose to use a Raspberry Pico 2 as the microcontroller for control over the spray duration. Although the PCB already contains an intermittent mode, 10 seconds is too long when trying to coat a glass substrate with NDs. Over-saturation causes the droplets to begin to pool together, causing the same distribution issues as the drop-cast method - this means that some experimentation when first using the device with a given solution is important as allowing large pools of liquid to form on the substrate will cause the various coffee ring and agglomoration artefacts seen with drop casting. The detailed descriptions below explain how our devices enable modification of the PTD on time to prevent such pooling of solution.

The method for feeding solution onto the transducer disc also required careful evaluation. The orientation of the disc and consequently the direction of the aerosol needed to be considered; we quickly ruled out an orientation that would give an upward-directed spray. This is both because this orientation requires a reservoir large enough to support deposition and puts constraints on the geometry of our device when trying to get uniform deposition. Orienting the disc to spray downwards should allow us to use less solution by delivering it directly to the upper surface of the PTD. However, we found that directly depositing a ND solution onto the upper surface of the PTD (i.e. the one that does not face the sample) would lead to the solution flowing through the holes in the disc under gravity and then being held as a larger drop by surface tension on the undersurface of the PTD. If the PCB driver is turned on at this point, the drop falls as a whole and the distribution outcome is the same as the drop-cast method. There is a simple solution to control the delivery of solution to the PTD. The atomiser kits usually include a cotton wick which delivers the solution through capillary action and prevents free-flow of the solution through the mesh when the PTD is not oscillating. We resized the wick to retain the target volume of ND solution and act as a buffer between the solution and the mesh, ensuring gradual delivery (Fig.2.d). Kuo et al. (13) have previously shown that the use of fibrous sorbent material, such as this cotton wick, will not affect droplet size distribution.

Finally, we needed to design an enclosure that would hold the PTD, electronics and allow the substrate to sit at a suitable distance from the PTD for uniform coating. 3D printing allows for quick and easy prototyping and has allowed us to design an enclosed system with a standardised distance between the PTD and the drawer where the desired substrate to coat is held (hereafter referred to as the sample drawer (Fig.2.e). We found that a distance from PTD to substrate of 80 mm worked well. This distance is short enough to minimise the ND solution wasted through being distributed on the chamber walls while allowing some dispersal of the aerosol droplets in the air to prevent oversaturating the coverslip. Note that saturation is still possible if individual on times for the PTD are long enough that the deposited droplets reach a density where they begin to merge. Thread inserts compatible with 3D-printed materials were also used to secure a watertight seal on the transducer disc holder (Fig.2.a). Across the three models, the principle function remains the same. The following characteristics are shared across each design and are shown in Figure 2:

### Cost Calculations

Three variations of this design have been made to accommodate different budgets and experimental needs, with their associated costs stated. The cost calculations we estimate are based on the prices we paid in Scotland, UK. As we used a Bambu Lab X1C printer, we used the Bambu Studio cost calculator to estimate the cost of printing materials for each device. With regards to the PTD and drive electronics, a typical kit with the disc, PCB and a cotton wick element included will cost £2.50. We bought a pack of 5 kits for £7.99 which brings the cost of 1 kit to £1.60. The 3D print cost is estimated to be £1.75 for printing the simplest model design which brings the total cost to £3.35 excluding a standard 5V power supply. This is considered our base cost: The lowest price needed to make the nanoparticle nebuliser design. From the base cost, price will increase with the addition of electronics for better aerosol control.

- Base price: £3.35
- Additional costs for electronic control:
  Microcontroller - We used a Pico 2 (Raspberry Pi, UK) which retails for £4.80 (as of November 2026)
  - Circuit components - common circuit components were used which is discussed in Section and costs around £1.02 in total
  - Optional Pimoroni explorer base (Pimoroni, UK)
    - for better user-friendliness and an interactive experience, the base costs £25 (as of November 2026) and has a 1.54-inch LED screen with 4 tactile buttons.

The different models and their design goals are given below:

### Model A

This is the simplest design that still gives the full benefit of the improved nanoparticle distribution that a PTD allows. It uses the minimum material needed for the effective deposition of nanoparticles and relies on the button switch found on the piezoelectric disc PCB. The primary advantage of this model is its compact design, which enables an improved distribution pattern while minimising material usage and reducing overall cost. However, Model A cannot provide any fine control over the aerosol, as it requires the user to switch between modes manually. The model only requires the base cost.

### Model B

This model was designed to incorporate a microcontroller to include greater control over the aerosol switching times. The casing has been modified to enclose the electronics at the front. The switching electronics use an optocoupler to keep the PTD, PCB, and the microcontroller circuits isolated, thereby protecting the typically 3.3V digital ports of the microcontroller from any voltage spikes caused by the PTD driver. A micropython script, that runs automatically when the microcontroller powers on, uses user-defined parameters to define the on-off cycle and number of cycle repeats to allow repeatable deposition according to a suitable protocol defined by the user. These parameters can be changed on a PC and uploaded to the microcontroller.

With the addition of a microcontroller and a small increase in filament used, the price of this model is slightly higher. We estimate the total to be £7.65.

### Model C

This is the most expensive and interactive version; the inclusion of a Pimoroni explorer base (20) allows scope for the user to change key settings without needing to connect the microcontroller to a PC. This version has nearly the exact same casing as Model B, with the main change being a cutout in the electronics cover for the LED screen. We have created a micropython script (21) that will allow the user to:

- Program and save up to 3 aerosol-dry duration patterns.
- Switch to a manual on/off control.
- Track which step the program is on with a progress bar.
- Repeat the aerosol-dry duration pattern over a set number of cycles.
- Sound a buzzer to indicate the finished program.

Incorporating the additional electronic control costs with the optional Pimoroni base and more print material used, the total cost for Model C is £32.55.

A summary of the model comparisons is highlighted in Table 1.

**Table 1.**
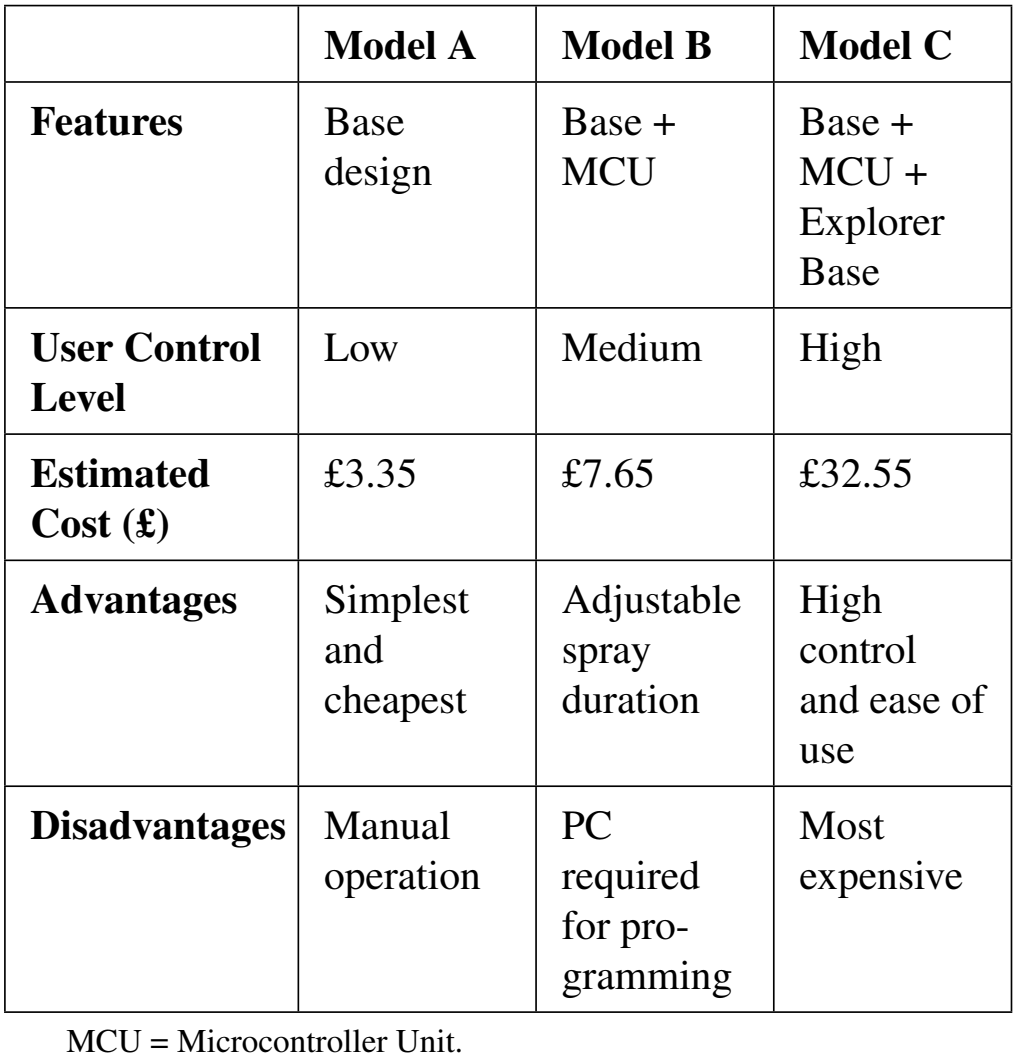
Summary of Design Differences Between Nebuliser Models.

### Electronics

Very few electronics are required to build the nebuliser control switch. Figure 6 illustrates a basic schematic of the circuit which employs an optocoupler to isolate the PTD, PCB, and the microcontroller circuits but still relays electronic signals by optically interconnecting them. The NPN transistor acts as a current-sinking switch so that low-power signals from the microcontroller can control the PCB. The electronic components to connect the microcontroller, PTD and PCB circuits were chosen as they are all historically well established parts that are readily available, cheap and have many technical resources that provide support. Please note that although this design uses a Raspberry Pi Pico 2, any microcontroller (such as an Arduino or ESP32 device) would be sufficient but might require adjustments to the circuitry and/or the software. This model has only been tested using the Pico 2.

**Fig. 3.**
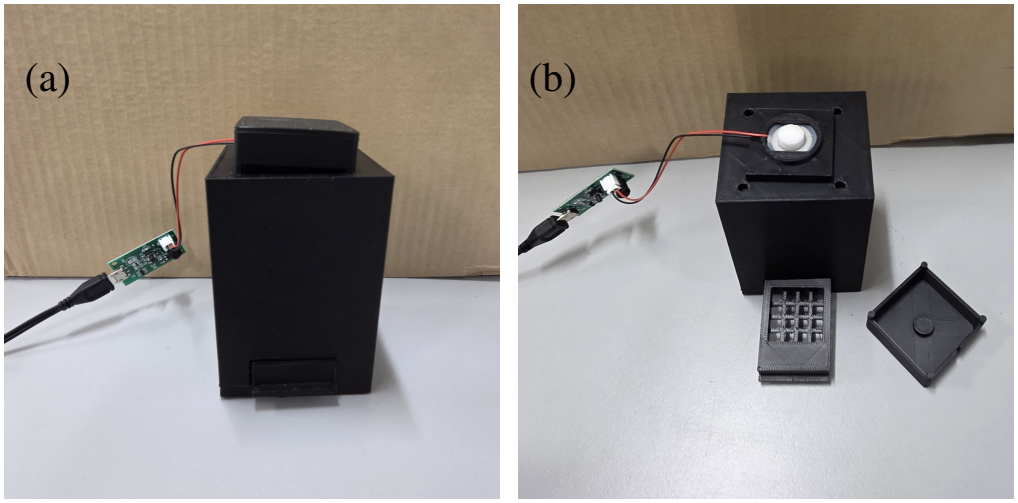
Nanoparticle Nebuliser Model A design | (a) shows the device with the sample drawer closed and the transducer disc covered; (b) shows the top view with the sample drawer pulled out and the lid removed, where the wick and transducer disc can be seen exposed. Both images show the transducer disc PCB connected on the left. Height = 115mm, width = 60mm

**Fig. 4.**
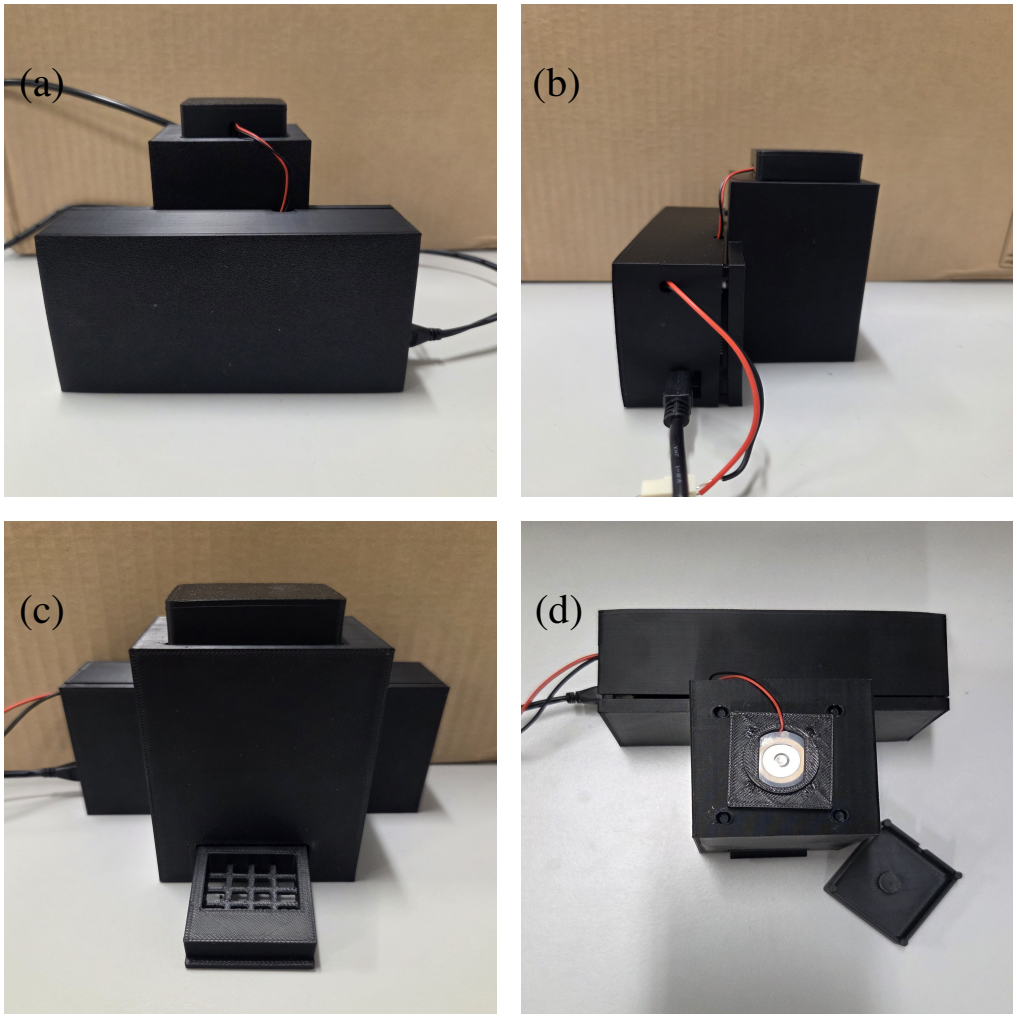
Nanoparticle Nebuliser Model B design | (a) and (b) show the front and side of the device, respectively. The side view in (b) shows the 2 sets of wires that connect the microcontroller and piezoelectric transducer disc PCB to power. (c) shows the back view with the sample drawer pulled out and (d) shows a top view with the lid removed, where the transducer disc can be seen exposed. Height = 115 mm, width = 126 mm

**Fig. 5.**
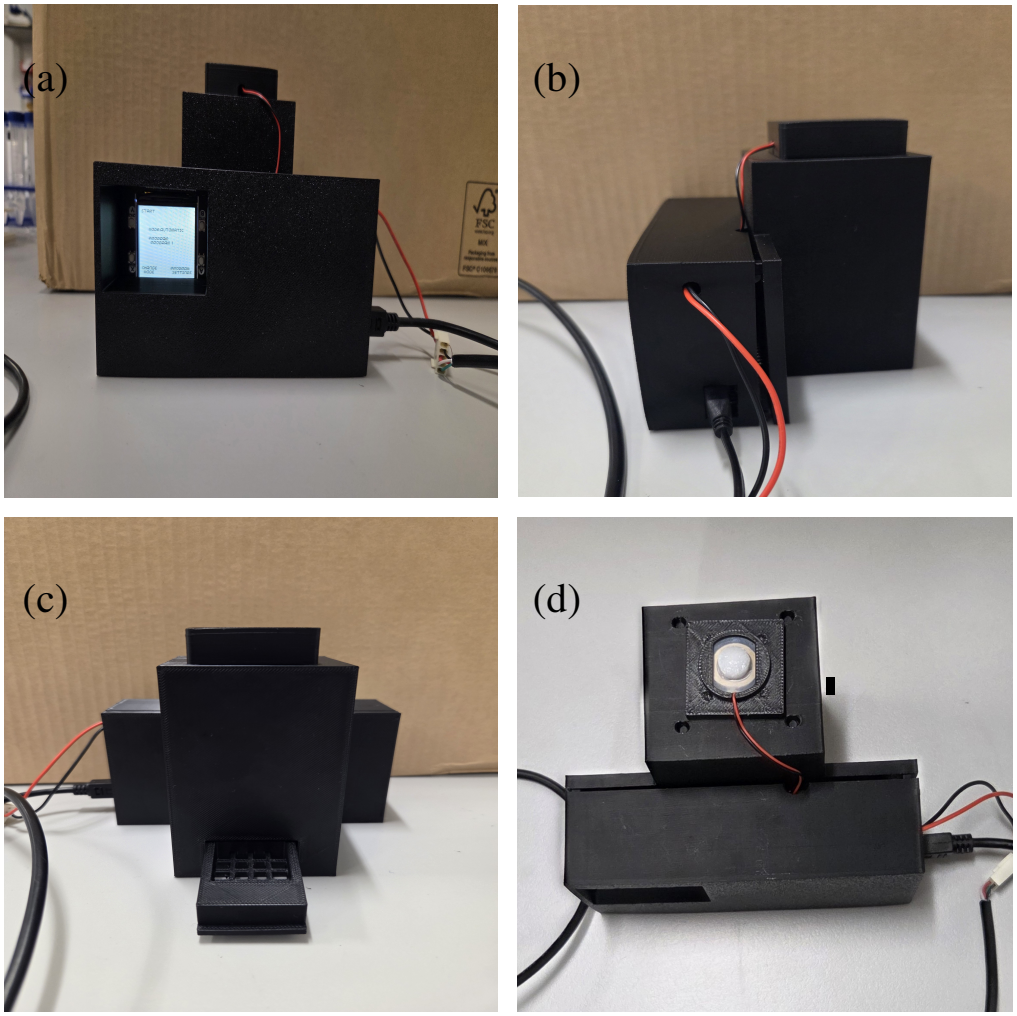
Nanoparticle Nebuliser Model C Design | (a) Front view of the device showing the LED screen, followed by (b) a side view illustrating the two sets of power connections for the microcontroller and piezoelectric transducer disc PCB. (c) Rear view with the sample drawer extended, and (d) top view revealing the piezoelectric transducer disc. Device dimensions: height = 115 mm, width = 126 mm.

**Fig. 6.**
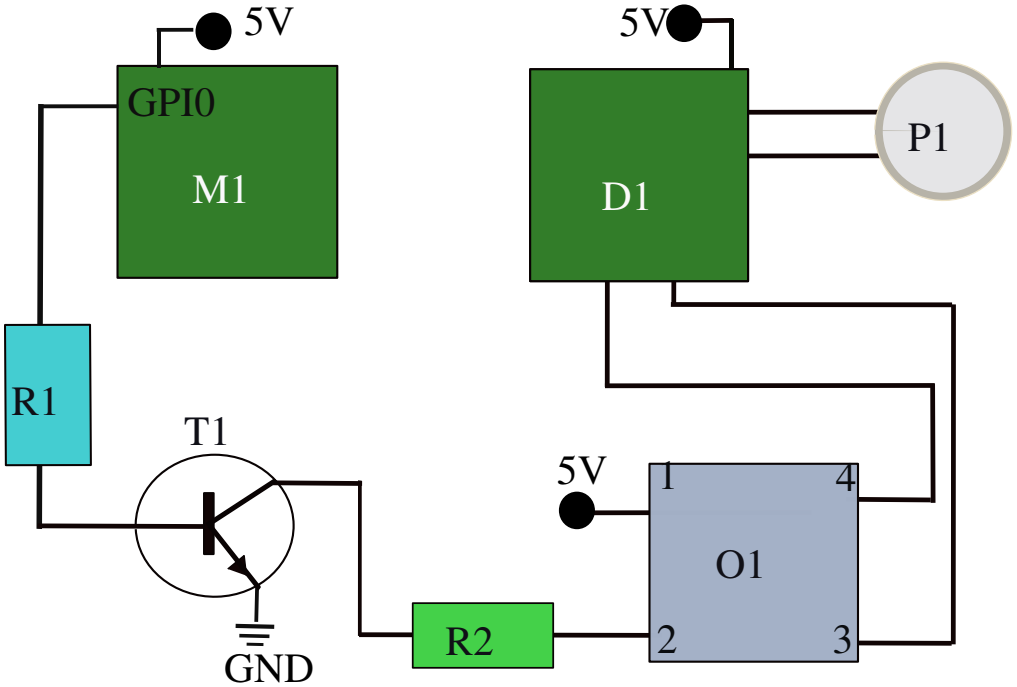
Schematic of connections between the electrical components in the nanoparticle nebuliser. (M1) Microcontroller - Raspberry Pico 2 (Raspberry Pi, UK), (T1) NPN transistor (BC548B)(RS Components, UK), (D1) piezoelectric transducer disc PCB driver. (P1) Piezoelectric transducer disc, (O1) Darlington optocoupler (FOD852) (ONSEMI, Thailand). (R1) 10K Ω Resistor. (R2) 16K Ω Resistor

### Printing

The casings for all three models are made from ABS and printed using a BambuLab X1-Carbon 3D printer. We used a BambuLab textured plate as a printing base and had printed tree supports enabled. Additionally, a 3mm inner and outer brim was added to the settings to ensure better adhesion to the plate during printing. Print settings may need to be adjusted if printed in different material and/or on a different 3D printer.

## Results

### Preparation of the ND solution

A stock of 140 nm NDs from Sigma-Aldrich (Part no.: 901800-5ML, Lot no: MKCH0420) was mixed rapidly using a vortex mixer (Starlabs, Germany) to resuspend ND particles that had settled at the bottom of the container. The homogenised stock of NDs was then used to prepare a 1:100 and a 1:1000 dilution with distilled water. These dilutions were then sonicated at room temperature for 30 minutes. Sonication was carried out for the purpose of breaking up agglomerates within the solution, however we have not optimised the duration and temperature of sonication in regards to the depositing technique. It is possible that some small (<1 *µm*) agregates of ND are present in the solution, even after sonication

### Nanoparticle Concentration and Volume Considerations

We evaluated the necessary concentration needed to produce a good distribution using the nebuliser. Previous use of the drop-casting technique with NDs as illustrated in Figure 1, showed sufficient coverage of NDs, albeit the technique demonstrated undesirable distribution artifacts such as large agglomerate formation and the’coffee-ring’ effect. These distribution artifacts are produced when using both 1:100 and 1:1000 dilutions in the drop-casting deposition method. Given that we saw areas of suitable uniform distribution with these two dilutions when drop-casting, we decided to test these two concentrations again with the nebuliser. We saw, as illustrated by Figure7, both concentrations were compatible with the nebuliser design to produce the desired distribution. A sufficient volume of ND solution is needed to wet the wick and give the desired random but uniform distribution. Our initial test with 200 µL of solution gave good results for the 20mm diameter substrates we used. The volume will need to be optimised for other applications. Other nanoparticles may not pass through the mesh as readily as smaller particles, resulting in reduced deposition efficiency and surface coverage during each spray pass. Consequently, achieving the desired coating thickness may require additional passes, which can increase processing time and introduce solvent loss through evaporation during the drying intervals between successive coatings. Therefore, optimisation for specific applications will require testing different volumes of solvent that may also depend on how many cycles are programmed, the spray and wait durations and the level of saturation desired on the coating substrate. The wick size and lid height needs to be adjusted accordingly to facilitate the distribution with the corresponding volume. For our purposes to characterise NDs, 200 µL is sufficient for 1 cycle of a 2 second aerosol generation. Using 200 µL onto Model A’s cotton wick, two glass 12mm circle cover slips (Part no.: CG15NH1, Thorlabs, UK) were coated with NDs with no other surface preparation of the substrates. One coverslip was coated with the 1:1000 dilution and the other was coated with the 1:100 dilution. The aerosol generation to coat both coverslips lasted 2 seconds and left to dry for 10 minutes. The coated coverslips were then adhered onto glass slides using a drop of immersion oil and sealed in place with nail varnish. The slides were then imaged under an oil immersion 100X objective lens on a custom widefield microscope. Representative images are shown in Figure.7

**Fig. 7.**
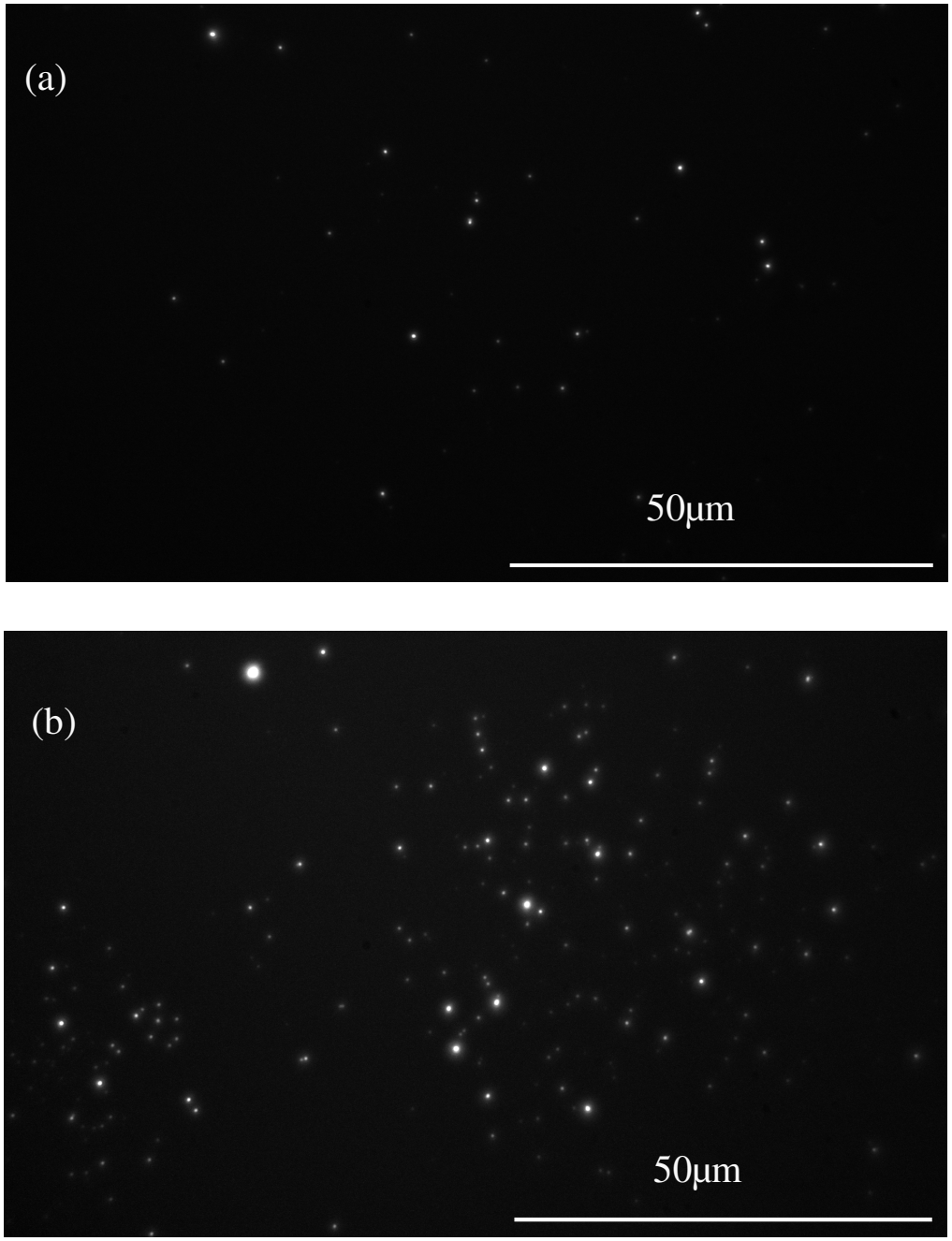
Representative images of 140nm ND distribution which were deposited using Model A’s nebuliser design onto a glass coverslip with no surface preparation. (a) shows the distribution when using a 1:1000 dilution, and (b) shows the distribution when using a 1:100 dilution of NDs. Both images show uniform and random distribution; however, (b) has a more populated sample, as expected from the relative dilutions.

As illustrated by Figure 7, both images show a random but uniform distribution of NDs with the main observable difference being a more densely populated distribution on the coverslip that used the 1:100 ND dilution. We found that both concentrations are compatible with the nebuliser design and produce distribution patterns suitable for our applications.

### Comparison of deposition methods

To compare the distribution of the nanoparticles using the nebuliser versus a traditional method, 2 coverslips were prepared on the same day using the same materials but different depositing methods. One was coated with NDs using the Model C design and the other was coated using the drop-cast method. 200 µL of a 140 nm ND solution at a 1:100 dilution from stock was pipetted onto the cotton wick of Model C and then deposited onto a coverslip using the default program from the control software. The default program is set to generate the aerosol for 2 seconds and then wait 5 minutes for a total of 1 cycle. For the drop-casting method, 20 µL of the same solution as a sufficient volume to cover 95% of the other coverslips’ surface area. Before pipetting the required volume for either technique, the nanodiamond solution was gently mixed by repeated pipetting to ensure the NDs were uniformly resuspended. The coverslip that was prepared using the drop-casting method was then left covered by a petri-dish lid to dry (this is to prevent any contamination from any floating dust). Both samples were imaged as described in subsection. Six images were taken of each coverslip, with the imaging position randomly shifted in both the X and Y directions between images. Figure 8 shows two representative images from the samples.

**Fig. 8.**
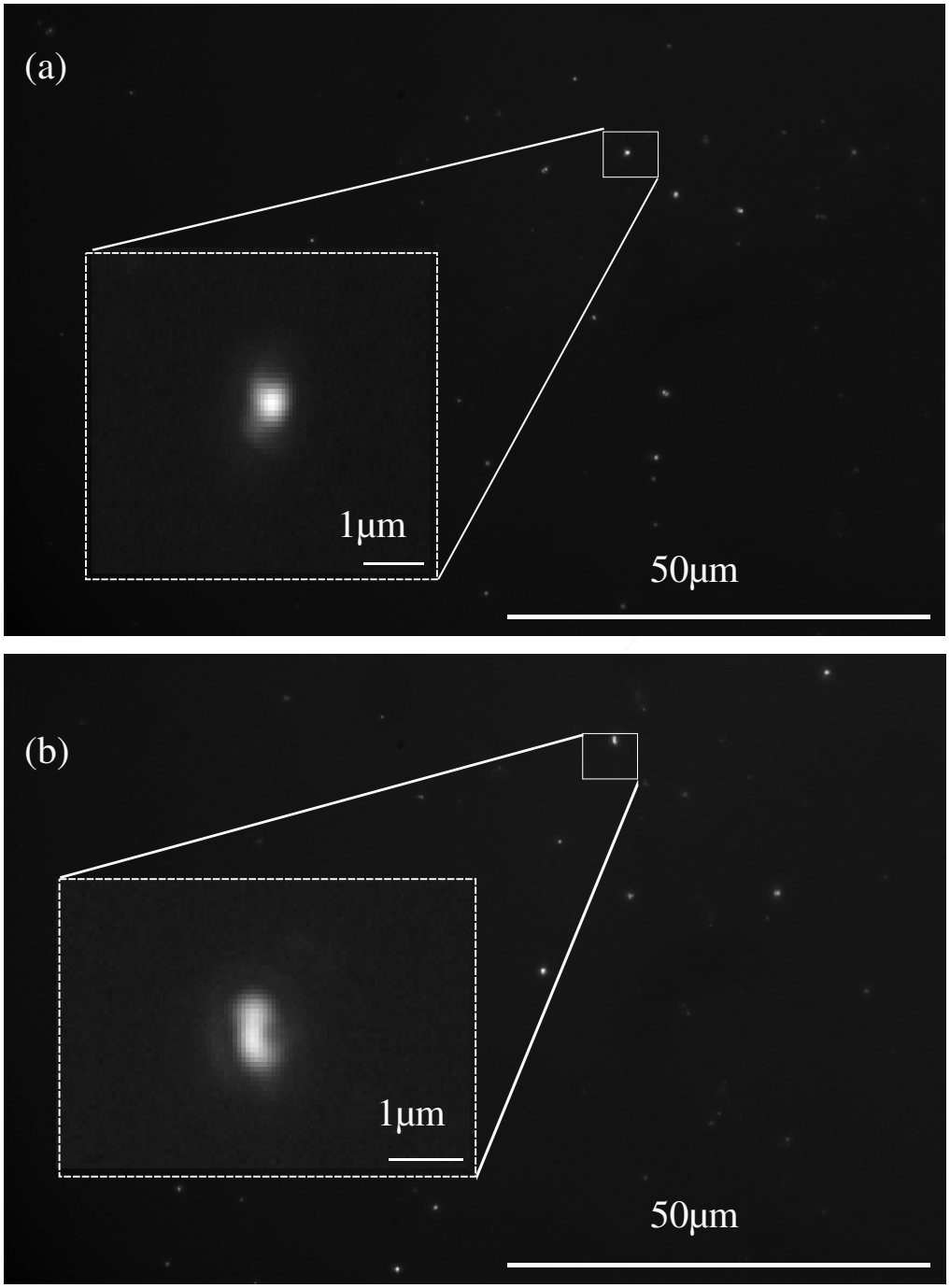
Representative images (a) and (b) showing distribution of 140nm NDs deposited using Model C’s nebuliser design onto a glass coverslip with no surface preparation

There is still evidence of agglomerates within both images, as some particles will appear bigger and/ or seem to fluoresce brighter than the rest. This is to be expected as the method of distributing NDs using the nebuliser could only prevent agglomeration during drying. Agglomerates that pre-exist in the stock solution that did not separate during the vortexing and sonication phase and that are a small enough to fit inside the aerosol droplet, would still be found in the distribution using the nebuliser. Size variations for the NDs themselves may also arise from manufacturing tolerances. The NDs used in this study had a mean hydrodynamic diameter of 140 nm, as measured by Dynamic Light Scattering (DLS) in water, with the manufacturer’s data sheet showing particle sizes ranging from 125-155 nm. Consequently, some particles may have contained almost twice more NV centres than others, as the number of NV centres generally scales with particle volume. This variation in NV centre population could therefore contribute to the observed discrepancies in fluorescence intensity. To ensure nanoparticles deposit uniformly onto a substrate while remaining completely monodisperse, additional preparation steps are required (22, 23). Nevertheless, the degree of agglomeration is highly reduced when using the nebuliser as suggested by the size of agglomerates in Figure 8 and we judge the devices to have met our initial design goals.

## Conclusion

We have presented 3 low-cost open-hardware designs that address a long-standing challenge when using nanoparticles. The design elements common in all 3 models offer a reliable and replicable deposition technique that delivers a uniform and random distribution of NDs. We created these 3 designs to provide suitable options in respect to cost, ease of use and level of experimental control needed. The distribution using the nebuliser depositing technique is preferable compared to the distribution from methods such as the drop-cast technique, which produces ‘coffee-ring’ artifacts and agglomerated clusters. Other coating devices, such as a spin coater can cost anywhere between £1000 - £6000+ whereas our design at minimum costs £3 and uses 200 µL. This stark contrast emphasises the comparative affordability and low wastage capabilities of our designs. Furthermore, we have provided mutliple design options that correspond to the level of user-friendliness and control that may be called for in a given application.

We have demonstrated uniform and random distribution with NDs, but our designs have not been tested with other nanoparticles. The hardware may need to be be adapted to suit the particular nanoparticle and/or the specific application and we have made suggestions of key parameters that may be optimised for other applications.

## ACKNOWLEDGEMENTS

We thank Dr Rebecca Craig for her initial testing as part of earlier research within the group. We also thank the electronic technicians of the physics department in the University of Strathclyde for their overall technical help.

